# The epilepsy-causing T314A mutation decouples KCNT1 from Na^+^, pH and voltage and renders it resistant to pore-blocking drugs

**DOI:** 10.64898/2026.11.25.769290

**Authors:** Sharmeen Saqib, Rashid Hussain, Zeeshan Shaukat, Katie J. Simmons, Jonathan D. Lippiat, Stuart M. Brierley, Michael G. Ricos, Leanne M. Dibbens, Grigori Y. Rychkov

## Abstract

Gain-of-function mutations in the *KCNT1* gene encoding a sodium-activated potassium channel (KNa1.1, KCNT1) cause a spectrum of epilepsy disorders. *T314A* is a channel pore mutation reported in a patient with developmental epileptic encephalopathy. Unusually, it does not increase current amplitude, but does abolish KCNT1 voltage dependence. Using whole-cell and inside-out patch clamp of HEK293T cells expressing wild-type (WT), homomeric T314A, or heteromeric T314A/WT KCNT1, together with *in silico* modelling and a humanised *Drosophila* seizure model, we examined how T314A alters channel function and pharmacology. T314A removed the dependence of KCNT1 on intracellular Na⁺, its voltage dependence, and its inhibition by intracellular acidification, and reduced the unitary conductance more than ten-fold. The mutation also reshaped drug sensitivity. The pore blocker antrafenine, predicted to be coordinated by the T314 side chain, no longer inhibited the channel at concentrations up to 10 µM, while nelfinavir, also a pore blocker, retained activity but with much lower potency. *In silico* models of drug binding to the mutant pore validated this differential loss of affinity. Heteromeric T314A/WT channels displayed properties intermediate between WT and homomeric T314A. Consistent with the loss of block *in vitro*, the seizure phenotype of *Drosophila* expressing T314A KCNT1 was not improved by either antrafenine or nelfinavir, in contrast to flies carrying other KCNT1 patient-specific mutations. These results identify T314 as part of a selectivity-filter gate that integrates regulation of KCNT1 by Na⁺, pH and voltage and determines drug binding, and show that pore mutations can confer resistance to pore-directed blockers, underscoring the need to test candidate drugs against each mutation to optimise the treatment of KCNT1-disorders in affected individuals.

**Highlights:**

- T314 forms part of a selectivity filter gate controlling KCNT1 function
- T314A decouples KCNT1 from Na^+^, pH and voltage and reduces its conductance
- T314A weakens block of KCNT1 by antrafenine and nelfinavir
- *In silico* models confirm loss of drug binding at the mutated T314 residue
- Both drugs fail to stop seizures in T314A KCNT1 *Drosophila* epilepsy model

## 1. INTRODUCTION

KCNT1 (K_Na_1.1, Slo2.2, or Slack) is a Na^+^ activated K^+^ channel highly expressed in different regions of the CNS, but also in heart and skeletal muscle, spleen, bone marrow, and some other tissues (Bhattacharjee et al. 2002; Yuan et al. 2003). The main function of KCNT1 is to hyperpolarise the membrane potential when intracellular Na^+^ concentration is elevated above the resting levels due to activity of Na^+^ channels and transporters (Bhattacharjee and Kaczmarek 2005; Kaczmarek 2013). So far, no evidence has been reported of human disease related to loss of function of KCNT1, however, gain-of-function mutations in *KCNT1* gene cause epilepsy with symptoms ranging from mild to severe including developmental and epileptic encephalopathies (DEE) and intellectual disability (Barcia et al. 2012; Heron et al. 2012; Lim et al. 2016; Moller et al. 2015). One of the *KCNT1* human mutations that cause severe atypical DEE with global and severe neurodevelopmental delay is *T314A* (Rychkov et al. 2022; Bonardi et al. 2021). Our previous investigation of human T314A KCNT1 channel properties using heterologous expression in HEK293T cells and patch clamp electrophysiology suggested that unlike most known GoF *KCNT1* mutations, *T314A* does not increase KCNT1 current amplitude, but does increase the open probability of the channel at hyperpolarising potentials, essentially removing its voltage dependence (Rychkov et al. 2022). Furthermore, this mutation reduces KCNT1 unitary conductance and activation by intracellular Na^+^ (Rychkov et al. 2022). Recently, T314 in the pore of KCNT1 was suggested to participate in coordination of two known drugs, antrafenine and nelfinavir, that block KCNT1 pore with high efficacy (Ricos et al. 2025).

In the present work we investigated further the biophysical properties of the human T314A KCNT1 channel, including its unitary conductance, activation by Na^+^ and loxapine, dependence on intracellular pH, block by antrafenine and nelfinavir, and how *T314A* mutation affects the properties of heteromeric channels formed by WT and T314A-carrying KCNT1 subunits. It was found that unlike WT KCNT1, T314A KCNT1 does not require intracellular Na^+^ for activation and it is not activated by loxapine; it is not inhibited by intracellular acidification; it has unitary conductance more than 10-fold lower than the WT KCNT1; and it is not inhibited by antrafenine at concentrations up to 10 µM, but is still inhibited by nelfinavir, albeit with much lower efficacy. This corresponded well with the *in-silico* mutagenesis results. Furthermore, seizure phenotype in a humanized *Drosophila* T314A KCNT1 epilepsy model studied here was not affected by either antrafenine or nelfinavir, in stark contrast with *Drosophila* strains expressing KCNT1 channels carrying other patient-specific mutations (Ricos et al. 2025). The properties of heteromeric T314A/WT KCNT1 channels were generally in-between of the properties of homomeric T314A and WT KCNT1.

The results suggest that T314 in KCNT1 channel pore forms part of the activation gate, which mediates KCNT1 regulation by intracellular Na^+^ and pH. The data also suggest that antrafenine and nelfinavir are unlikely to be useful in treatment of epilepsy in people carrying the *T314A* mutation, and underscore the importance of drugs testing on every mutation for their suitability to treat human disease.

## 2. METHODS

### 2.1 Cell culture and transfections

Human embryonic kidney 293T cells (HEK 293T, American Type Culture collection, Rockville, MD) were maintained at 37 °C, 5% CO2 atmosphere, in Dulbecco’s modified Eagle’s medium (ThermoFisher, Australia) supplemented with 10% (v/v) of fetal calf serum (Gibco, USA), 2 mM L-glutamine, and 1% (v/v) non-essential amino acids. To express *KCNT1* constructs HEK293T cells plated on glass cover slips were transfected using Attractene Transfection Reagent (Qiagen, Germany) according to the manufacturer’s instructions and incubated for 24-30h before whole-cell patch clamping or 30-48h before inside-out membrane current recordings. For single plasmid transfections (*WT and T314A KCNT1*) 0.8 µg of the plasmid were used, whereas for *WT/T314A* co-transfections the amount of each plasmid in the transfection mixture was 0.4 µg.

### 2.2 Mutagenesis

The full-length human *KCNT1* cDNA was originally sourced from OriGene (Rockville, MD, USA; Cat# SC311132) and subcloned into the pEF1α-Puro (∼6.5kb) vector with a N-terminal 6His-YFP tag for *in vitro* electrophysiology experiments and subcloned into pUAS-attB (Addgene, Watertown, MA, USA; cat#126411) vector for the *Drosophila* experiments. To introduce T314A (Thr314Ala), R928C (Arg928Cys) and G288S (Gly288Ser) mutation, site-directed mutagenesis of the *KCNT1* cDNA was performed at GenScript Biotech (Singapore) following the variant design described previously (Rychkov et al. 2022).

### 2.3 Patch clamping

Whole-cell patch-clamping of HEK293T cells expressing *KCNT1* constructs was performed using a computer-based patch-clamp amplifier (EPC-9, HEKA Elektronik) and PULSE software (HEKA Elektronik). The transfected cells were identified using Olympus IMT2 microscope and the fluorescence of the YFP or mCherry tag present in the *KCNT1* constructs. Whole-cell and inside-out patch clamping was performed at room temperature (23^○^C) using the following solutions. In whole cell patch clamp: control extracellular solution (solution A) contained 140 mM NaCl, 4 mM KCl, 2 mM CaCl_2_, 2 mM MgCl_2_, 10 mM glucose and 10 mM HEPES adjusted to pH 7.4 with NaOH; high K^+^ extracellular solution (solution B) contained 14 mM NaCl, 130 mM KCl, 2 mM CaCl_2_, 2 mM MgCl_2_, 10 mM glucose and 10 mM HEPES adjusted to pH 7.4 with NaOH; and control intracellular solution (solution C) contained 80 mM K gluconate, 50 mM KCl, 10 mM NaCl, 1mM MgATP, 10 mM EGTA and 10 mM HEPES adjusted to pH 7.3 with KOH. In some experiments 10 mM NaCl in solution C was replaced with 10 mM NMDG-Cl. For inside-out patch clamp, either solution A or B were used in the pipette (omitting glucose), and the following solutions were used to constantly perfuse the intracellular face of the membrane: solution D contained 110 mM KCl, 35 mM NaCl, 0.2 mM EGTA, and 10 mM HEPES-KOH (pH 7.4); and solution with high Na^+^ (solution E) contained 130 mM NaCl, 15 mM KCl, 0.2 mM EGTA, and 10 mM HEPES-KOH (pH 7.4). Patch pipettes were pulled from borosilicate glass and fire polished to give a pipette resistance between 1 and 2 MΩ for whole-cell patch clamping, and 2-4 MΩ for inside-out patches. In whole-cell configuration the series resistance ranged between 2.5 - 4 MΩ and was 80-90% compensated. The holding potential was set to −78 mV and cells with the membrane potential more positive than −70 mV were excluded from the analysis. Cell and the pipette capacitance were compensated for by the EPC-9 amplifier automatically. Leakage through the seal determined immediately before achieving whole-cell configuration was subtracted using “leak subtraction” function of the EPC9 amplifier. No P/N protocol have been used due to KCNT1 channel non-zero open probability even at very negative potentials (Kaczmarek 2013; Rychkov et al. 2022).

### 2.4 Analysis of patch clamping data

Data were analysed using GraphPad Prism 10 software (San Diego, CA, USA). All values are reported as mean ± standard deviation (SD) or mean ± standard error (SE), as indicated. To determine the pKa of pH dependence of KCNT1 channels and IC_50_ of KCNT1 inhibition by antrafenine and nelfinavir, the experimental data points were fitted with Hill equation of the form:

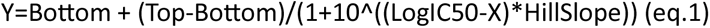

For dose-response curves the amplitude of the currents determined at each concentration of the drug was normalised to the current amplitude before drug application. For pH titration curves, the recordings obtained at different pH in each patch were normalised to the current amplitude at pH 7.4, averaged, plotted against pH_i_ and fitted with Hill equation. The curve maximum (Top) determined from the fit was then used to normalise the data again. This procedure does not change the curve slope or the inflection point. The resulting data and the titration curves are shown in the corresponding figures.

Single channel data were analysed using ANA software developed by Dr Michael Pusch (Istituto di Biofisica, Genova, Italy) (http://users.ge.ibf.cnr.it/pusch/programs-mik.htm). The amplitude histograms and the Gaussians generated by the ANA software were used to determine single channel current amplitudes of KCNT1 channels.

### 2.5 *In silico* modelling

The intracellular pore region of the chicken KCNT1 channel cryo-EM structure (PDB:5U70) assigned for docking studies was based upon the predicted binding of other inhibitors (Ricos et al. 2025). Docking poses for antrafenine and nelfinavir are as shown in Ricos et al. (2025). The corresponding T314A KCNT1 mutant was modelled using the Mutate Residues function in the Maestro GUI. Interactions were visualised using Pymol (version 3.1.8). For simplicity, numbering corresponding to human KCNT1 is shown throughout.

### 2.6 Generation of constructs and germline transformation

Three patient mutations: p.T314A, p.R928C and p.G288S were introduced into human *KCNT1* cDNA transcript NM_020822 by site-directed mutagenesis. A WT *KCNT1* construct was used as control. Each coding sequence was cloned separately into the pUAST-attB vector downstream of the upstream activating sequence (UAS), giving four constructs: UAS-*KCNT1*-WT, UAS-*KCNT1*-T314A, UAS-*KCNT1*-R928C and UAS-*KCNT1*-G288S. The presence of the intended mutation in each construct, and the absence of other changes, was confirmed by Sanger sequencing before injection. All constructs were integrated at the attP2 genomic landing site by PhiC31 integrase-mediated transgenesis at the Australian *Drosophila* Transgenic Facility, so every transgenic line carries a single insertion at the same genomic position (Bischof et al. 2007).

### 2.7 *Drosophila* stocks and culture

Flies were maintained at 24 °C under a 12 h light/dark cycle on standard fortified medium prepared according to our laboratory protocol (Hussain et al. 2024). Human *KCNT1* was expressed in GABAergic neurons using the GAL4-UAS system (Brand and Perrimon 1993) by *GAD1-GAL4* driver (Bloomington *Drosophila* Stock Centre, BL51630), as described previously (Hussain et al. 2024). Experimental flies were the progeny of *GAD1-GAL4* crossed with each UAS-*KCNT1* line (WT, T314A, R928C, and G288S). *GAD1-GAL4* crossed to UAS-*KCNT1*-WT served as the genotype control.

### 2.8 Bang-sensitive behavioural assays

Seizure susceptibility was assessed using a bang-sensitive assay adapted from established protocols (Hussain et al. 2024; Tao et al. 2011), which measures seizure-like responses induced by mechanical shock. Assay parameters and scoring criteria were optimised in our laboratory. Assays were performed between 11:00 am and 4:00 pm to minimise potential variations in behavioural responses associated with circadian rhythms and time of day. Male and female flies aged 3-5 days post-eclosion were collected under CO₂ anaesthesia and allowed to recover on food for 5-10 min before testing. Groups of 10-20 flies were transferred to a 100 ml glass measuring cylinder (inner diameter 29.5 mm; VWR, cat. no. 612-3836) and subjected to mechanical shock by tapping the cylinder 12 times against a flat surface. Behaviour was recorded for 1 min with a Panasonic 4K Camcorder HC-VX3.

Seizure-like behaviours in *Drosophila* include loss of posture, wing flapping, leg shaking, spinning, uncontrolled flight attempts and paralysis (Burg and Wu 2012; Mituzaite et al. 2021; Song and Tanouye 2008). Flies that stayed below the 2.5 cm mark within 10 s after shock were scored as seizing if they showed one or more of: wing flapping or buzzing, spinning, leg shaking, involuntary movements, uncontrolled flight attempts followed by falling, or uncoordinated climbing followed by falling. Flies in the post-ictal phase, lying motionless for a prolonged period upside down or in an abnormal posture, were also scored as seizing (Burg and Wu 2012). All assays and video analyses were performed blind to genotype.

### 2.9 Analysis of the effects of antrafenine and nelfinavir on seizure activity

Antrafenine Hydrochloride (Catalog number: TRC-A697800, Lot number 10-KSS-51-2) and Nelfinavir mesylate hydrate (Catalog number PZ0013, CAS Number: 159989-65-8) were each dissolved in absolute ethanol and mixed into fly food, with a constant volume of 1 µL ethanol per mL of food for every concentration (Hussain et al. 2024). Final concentrations were 0.0001, 0.0005, 0.001, 0.01, 0.1 and 1 µM for antrafenine and 0.0001, 0.001, 0.01, 0.1 and 1 µM for nelfinavir. A no-drug (0 µM) control received food with no drug and no solvent. Both drugs were tested in WT, T314A, R928C and G288S flies. The transgenic and WT *Drosophila* lines were created as described in Hussain et al. (2024) and Ricos et al. (2025). Crosses were set up in vials containing the drug-supplemented food; parents were removed after 10 days, and offspring were exposed to the drug throughout development and until testing. Adults aged 3-5 days were then assayed as above.

A minimum of 200 flies per genotype and drug concentration were analysed from three independent crosses, in groups of 10-20 flies per glass cylinder (n = number of groups). Results obtained under different conditions were compared using Brown-Forsythe and Welch’s ANOVA followed by Dunnett’s multiple comparisons test in GraphPad Prism 10.6.1 (Hussain et al. 2024).

## 3. RESULTS

### 3.1 T314A mutation changes basic properties of KCNT1 channel

To investigate how the T314A patient mutation affects the properties of KCNT1 channels, HEK293T cells were transfected with plasmids carrying either *WT human KCNT1* cDNA or *T314A human KCNT1* mutant cDNA, or co-transfected with both plasmids together. As previously described, cells transfected with *WT KCNT1* produced K^+^ currents with an outwardly rectifying I-V plot that exhibited saturation at potentials above 50 mV, whereas K^+^ currents mediated by T314A channels were linear between −120 and 50 mV, but also saturated at more positive potentials (Fig. 1A) (Rychkov et al. 2022). Cells transfected with equimolar amounts of both plasmids produced K^+^ currents similar to those of pure T314A, albeit with larger amplitude (Fig. 1A). For comparison, HEK293T cells transfected with an empty vector (GFP) showed small native outward currents activated at potentials above 20 mV. Although small, these native currents could introduce a significant error at highly positive potentials to also relatively small pure T314A currents (Fig. 1A). Therefore, to compare KCNT1 currents amplitudes we chose two points −100 mV and 10 mV, where contribution of the native currents to the total current amplitude was negligible. Compared to the WT inward K^+^ current at −100 mV recorded in the presence of 10 mM Na^+^ in the pipette solution, T314A current had a similar amplitude, but co-transfection of WT and T314A produced significantly larger currents (Fig. 1B). In contrast, the outward currents of T314A at 10 mV were significantly smaller, compared to WT KCNT1, whereas T314A/WT currents were similar to WT (Fig. 1B). In the absence of added Na^+^ in the pipette solution (nominal 0 mM Na_i_^+^), the amplitudes of the currents recorded in cells transfected with *WT KCNT1* were significantly smaller, as expected, than the corresponding current recorded using pipette solution with 10 mM Na^+^ (Fig. 1C). However, currents mediated by T314A KCNT1 or heteromeric T314A/WT KCNT1 recorded with or without 10 mM Na^+^ in the pipette solution did not significantly differ from each other (Fig. 1C). Previously we have demonstrated that T314A currents do not depend on intracellular Na^+^ concentration within 10 – 130 mM range (Rychkov et al. 2022). Data presented here suggest that KCNT1 T314A mutant channel does not require intracellular Na^+^ for opening.

**Figure 1.**
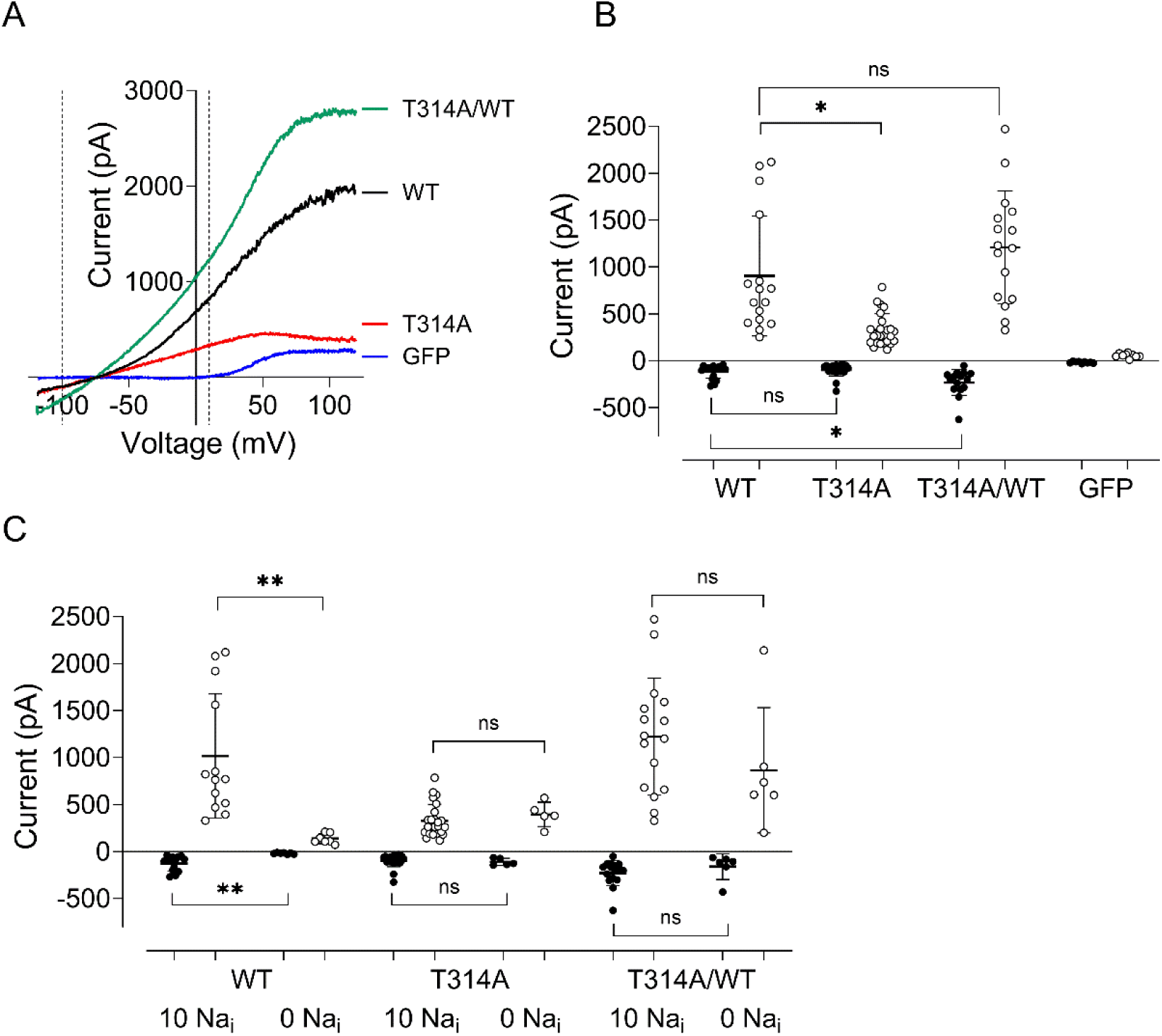
T314A *KCNT1* mutation affects KCNT1 current amplitude and dependence on intracellular Na^+^. **A**. Examples of the I-V plots recorded in response to 100 ms voltage ramps from −120 to 120 mV in HEK293T cells expressing either WT KCNT1, T314A KCNT1 mutant, both WT and T314A KCNT1, or an empty vector with GFP. Dashed vertical lines at −100 and 10 mV represent points used to compare currents’ amplitudes. **B, C**. The amplitudes of the currents determined using the recordings similar to those shown in panel A, at 10 mV (clear symbols) and −100 mV (filled symbols). Horizontal bars represent mean ± SD. Data on panels A and B were obtained using standard bath solution (solution A) and a pipette solution containing 10 mM Na^+^ (solution C). Solution C (10Na_i_) or solution C with 10 mM NMDG-Cl replacing 10 mM Na^+^ (0Na_i_) were used in the pipette in the experiments on panel C, as indicated.

It is well established that WT KCNT1 currents exhibit weak voltage dependence and slowly activate in response to depolarization (Fig. 2A) (Kaczmarek 2013; Yuan et al. 2003). Unlike WT KCNT1, T314A currents show very little or no voltage dependence and almost linear I-V plot between −120 and 50 mV (Figs. 1A, 2B). Co-transfection of both WT and T314A KCNT1 in equal amounts resulted in K^+^ currents with properties intermediate of WT and T314A, showing some activation at depolarizing potentials, but also a significant voltage-independent component (Fig. 2C).

**Figure 2.**
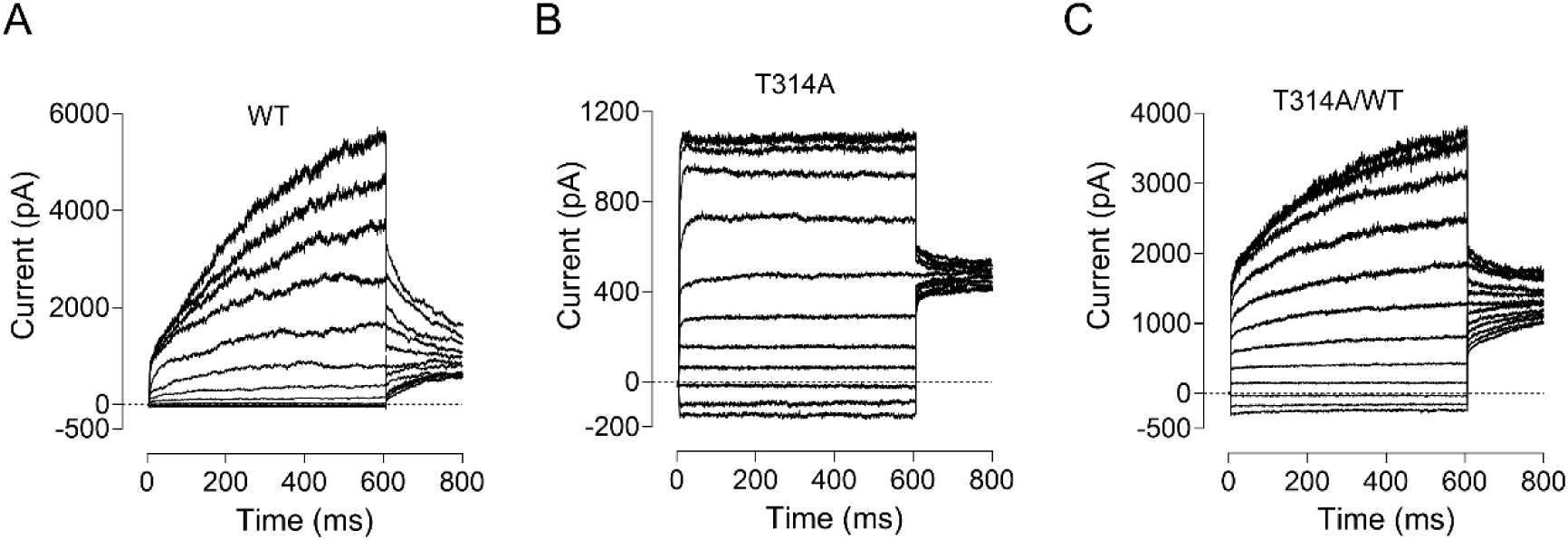
T314A *KCNT1* mutation affects KCNT1 current kinetics and voltage dependence. **A, B, C.** Examples of KCNT1 current traces recorded in response to 600 ms voltage steps ranging from −120 to 100 mV in 20 mV increments in HEK293T cells expressing either WT KCNT1 (**A**), T314A KCNT1 mutant (**B**), or both WT and T314A KCNT1 (**C**). Solution A was used in the bath, and solution C – in the pipette.

Intracellular Na^+^ is not the only activator of KCNT1 channel. It has been shown that several chemicals can open KCNT1 in the absence of Na^+^ (Biton et al. 2012; Yang et al. 2006). To investigate if T314A mutation affects not only channel activation by Na^+^ but also by other means, we used bath applications of 10 µM loxapine. Addition of loxapine to the bath in whole cell patch clamping of HEK293T cells expressing WT KCNT1 resulted in a significant increase in current amplitude (Fig. 3A). On average, WT KCNT1 current measured at 10 mV increased 5.52±0.95 times (p<0.0001, n=10, paired *t*-test) in the presence of loxapine (Fig. 3A, i). In contrast, loxapine had no effect on the amplitude of T314A currents (p=0.7960, n=4, paired t-test; Fig. 3B), and a smaller effect, compared to WT, on T314A/WT currents (1.89±0.31 times increase, p=0.0424, n=7, paired *t*-test; Fig. 3C). Although T314A KCNT1 is insensitive to intracellular Na^+^, it is potentiated by extracellular K^+^ (Fig. 3B). Replacing most of NaCl in the bath solution with KCl shifts the reversal potential of the WT KCNT1 I-V plot towards zero mV as expected, increasing the inward current, but slightly decreasing the outward current (0.92±0.09 times at 90 mV, p=0.0325, n=8, paired t-test; Fig. 3A, ii) and making the I-V almost linear (Fig. 3A). The I-V plot of T314A KCNT1 currents, however, becomes inwardly rectifying in the presence of 130 mM KCl in the bath with both inward and outward currents significantly potentiated (2.2±0.4 times at 90 mV p<0.0001, n=19, paired *t*-test; Fig. 3B). The I-V plots of KCNT1 currents recorded in cell transfected with both WT and T314A mutant KCNT1 and high K^+^ in the bath had properties in between of WT and pure T314A currents (Fig. 3C; 2.1±0.5 times increase at 90mV, p=0.0004, n=12, paired *t*-test).

**Figure 3.**
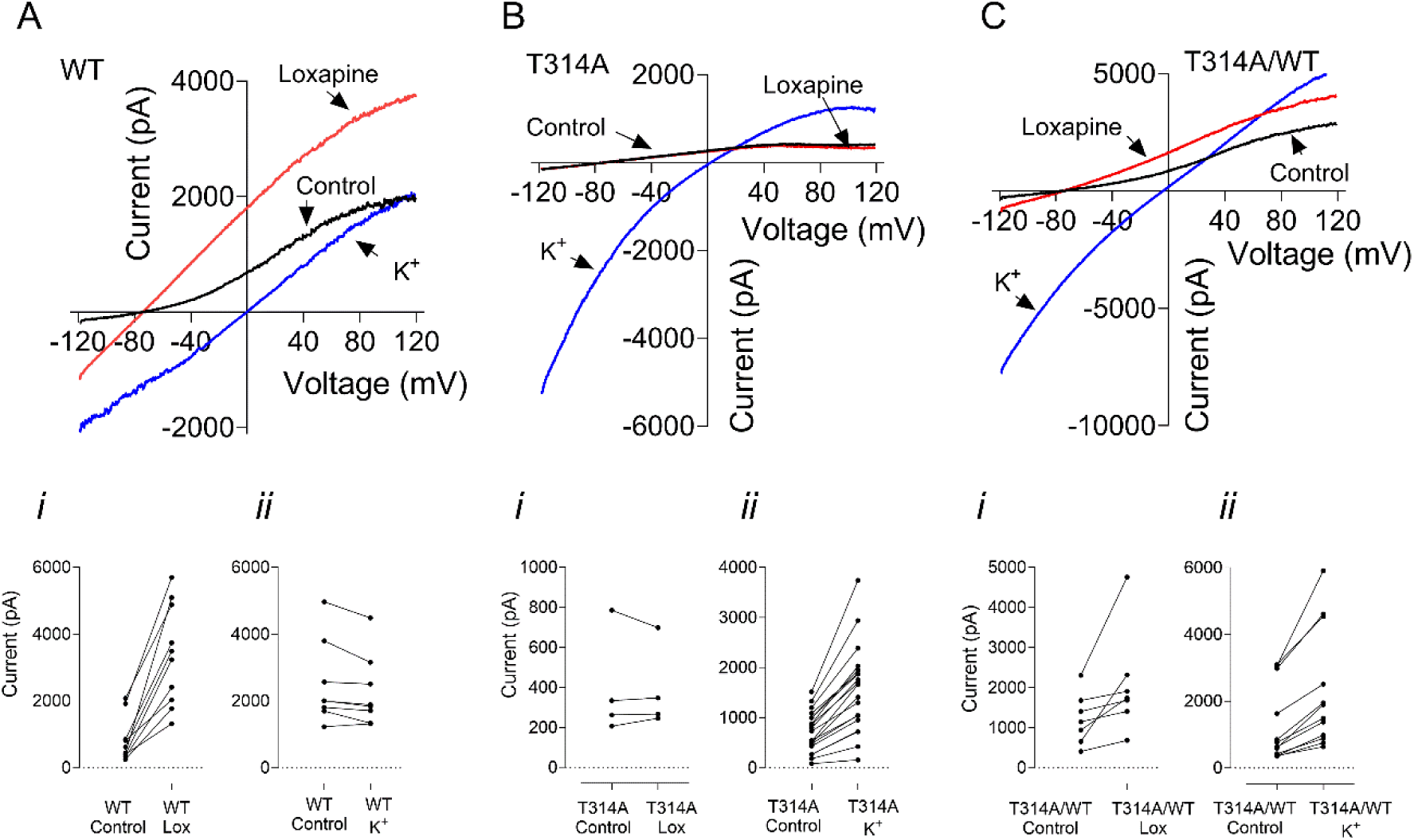
T314A *KCNT1* mutation abolishes KCNT1 current potentiation by loxapine, but introduces potentiation by extracellular K^+^. **A, B, C.** Examples of the I-V plots recorded in response to 100 ms voltage ramps from −120 to 120 mV in HEK293T cells expressing either WT KCNT1 (**A**), T314A KCNT1 mutant (**B**), or both WT and T314A KCNT1 (**C**), under control conditions (solution A in the bath, solution C in the pipette), presence of 10 µM loxapine in the bath, or after replacing solution A in the bath with high K^+^ solution (solution B), as indicated on the panels. The insets show the amplitudes of the current at 10 mV before and after application of loxapine (*i*), or at 90 mV before and after replacing solution A in the bath with solution B (high K^+^) (*ii*).

Previous attempts to record single channel activity of T314A mutant suggested that T314A unitary conductance is significantly smaller than that of WT KCNT1 (Rychkov et al. 2022). The single channel conductance of WT KCNT1 is relatively large and single channel activity can be readily recorded in cell-attached and inside-out modes (Kaczmarek 2013; Yuan et al. 2003). A typical recording of WT KCNT1 unitary currents in symmetrical K^+^ solution shown in Fig. 4A suggest a presence of at least three active KCNT1 channels which can be either closed or in one of the open states, the main open state (O1 or O2) or a substate (S1 or S2; Fig. 4A). Simultaneous openings of all three channels are obvious on the current trace, but too infrequent to be seen on the amplitude histogram. The chord conductances of these states are 150 – 170 pS for O1, and 45 – 55 pS for S1.

**Figure 4.**
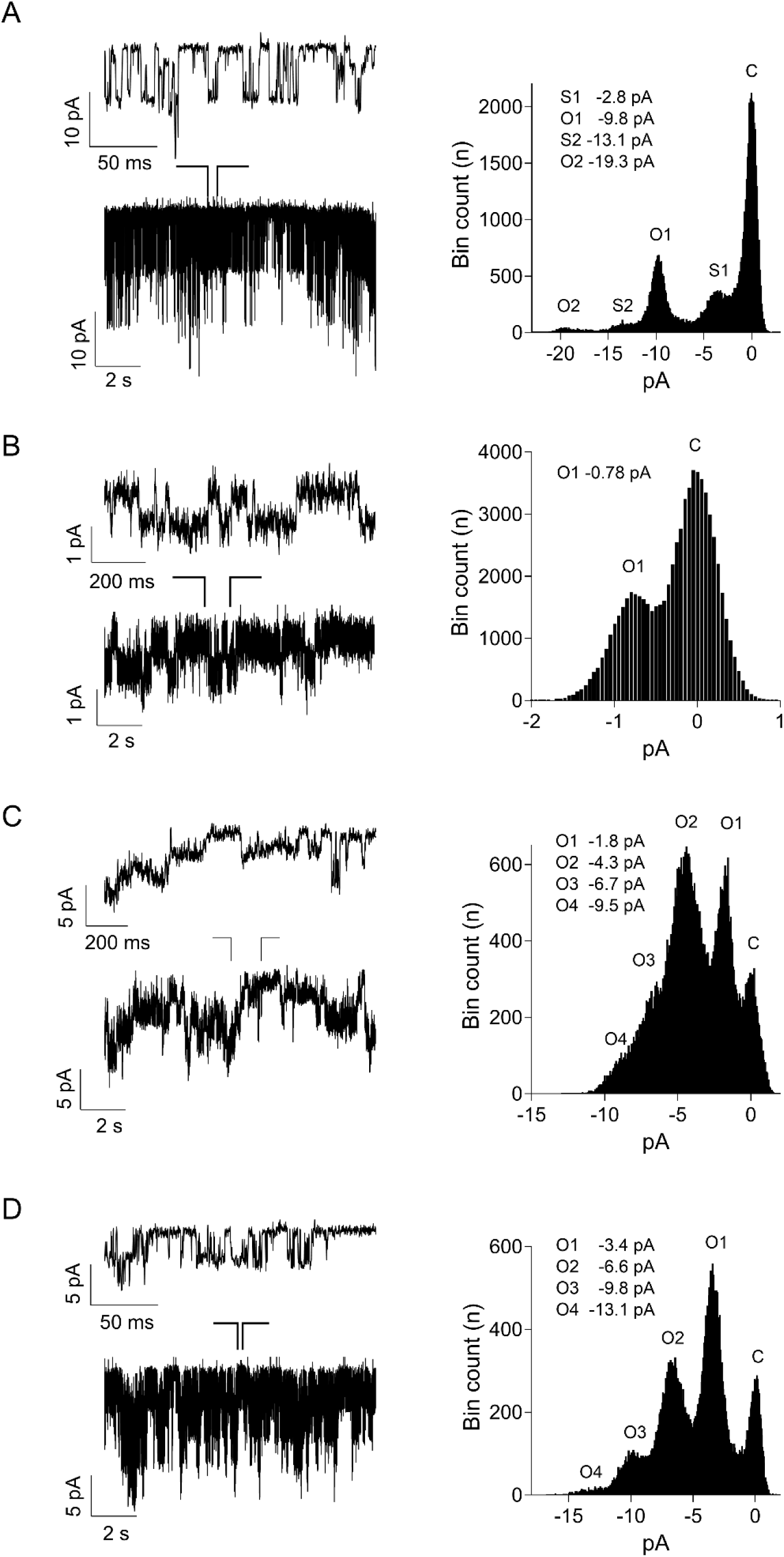
T314A *KCNT1* mutation affects single channel conductance. **A, B, C, D.** Examples of single channel recordings at −60 mV in “symmetrical” K^+^ (solutions B in the pipette and D in the bath) at shorter and longer time scales in cells expressing either WT KCNT1 (**A**), T314A KCNT1 mutant (**B**), or both WT and T314A KCNT1 (**C, D**). The corresponding all-points histograms are shown on the right. The single channel current amplitudes shown with the histograms were determined by fitting Gaussian functions to the histograms with the number of Gaussians corresponding to the number of the peaks in the histograms (fitted curves are not shown for clarity). All single channel data analysis and curve fitting were done using ANA software (open source, developed by Dr M. Pusch, Istituto di Biofisica, Genova, Italy)

Recording T314A unitary currents, however, still presented a challenge. Although it was occasionally possible to record small macroscopic-type T314A currents in outside-out patches which did not exhibit clear single channel openings, macroscopic T314A currents were never present in inside-out patches and any single channel activity that could be attributed to K^+^ channels was short lived. One such recording of a K^+^ channel in inside-out patch excised from a cell expressing T314A KCNT1 is shown in Fig. 4B. The single channel current of −0.78 pA at −60 mV in this example corresponds to a unitary conductance of 13 pS.

Similarly to WT KCNT1, macroscopic and single channel currents of heteromeric WT/T314A channels could be easily recorded in inside-out patches from cells co-transfected with equimolar amounts of WT and T314A KCNT1 containing plasmids (Fig. 4C, D). All patches contained several channels and multiple levels of unitary currents. In the examples shown (Fig. 4C, D), the amplitude histograms could be fitted with Gaussians with 5 peaks representing a closed state and up to 4 open channels with conductances ranging between 30 – 45 pS in Fig. 4C, and around 55 pS in Fig. 4D. Different single channel conductances were presumably due to different stoichiometry of WT and T314A subunits in the heteromeric channels.

### 3.2 T314A mutation reduces KCNT1 dependence on intracellular pH

It has been shown previously that WT KCNT1 channels are inhibited by intracellular acidification with pK_a_ around 7 (Ruffin et al. 2008). The nature of KCNT1 dependence on pH_i_ is not known; however, the most likely mechanisms are protonation of some acidic amino acids or histidine residues in the ion conduction pathway or in the Na^+^ binding site that mediates channel opening. Since the T314A mutation affects KCNT1 dependence on intracellular Na^+^, we investigated if it also affects KCNT1 dependence on intracellular pH. As mentioned above, it was not possible to obtain inside-out patches with macroscopic T314A currents. Therefore, we tried to compare the effects of the acidic pipette solution (pH 5.8) on the dynamics of WT and T314A KCNT1 currents within the first 4-5 minutes after achieving the whole cell configuration. The amplitude of the current at 10 mV recorded in each cell right after the break-in was compared to the amplitude of the current 4-5 minutes later when, presumably, the effect of the acidic intracellular pH has fully developed. In cells expressing T314A mutant the amplitude of the current did not change significantly within this time (1.20 ± 0.22-fold increase; paired t-test, P=0.0521, n=7; not shown), whereas in cells expressing WT KCNT1 channel the amplitude of the current decreased to 0.57 ± 0.18 of the initial value (paired t-test, P=0.0243, n=5; not shown). Although an acidic intracellular pipette solution did decrease WT KCNT1 current, the effect was significantly weaker than expected (Ruffin et al. 2008). The reason for that most likely is the increased activity of Na^+^-H^+^ antiporter in HEK293T cells at acidic pH_i_ and uncontrollable increase in Na^+^ concentration in submembrane space which counteracts the effect of low pH on KCNT1 (Lang et al. 2003). Therefore, we compared pH_i_ dependence of WT KCNT1 with that of T314A/WT heteromeric channels which could be readily recorded in inside-out patches. At physiological K^+^ gradient, the outward KCNT1 current recorded in inside-out patches either as macroscopic or single channel current displayed a strong dependence on intracellular pH with pK_a_ of 7.0 ± 0.10 and almost complete block at pH 5.6 (n=6; Fig. 5A, B), similar to that reported previously (Ruffin et al. 2008). As the amplitude of T314A/WT currents recorded in inside-out patches at physiological K^+^ gradient is quite small, we used a reversed K^+^ gradient and high intracellular Na^+^ to increase the size of the current. Unlike pure T314A currents which showed no dependence on intracellular Na^+^ in whole cell patch clamp between 10 and 130 mM (Rychkov et al. 2022), currents mediated by heteromeric T314A/WT channels recorded in inside-out patches increased significantly when Na^+^ concentration in the bath increased from 35mM to 130 mM (on average from −91 ± 73 pA to −450 ± 285 pA at −100 mV (mean ± SD, n=11)). It should be noted that the increase of the current amplitude at −100 mV was due to both, potentiation by Na^+^ and an increase in the driving force for K^+^ by about 50 mV. For reference, WT KCNT1 currents recorded under the same conditions increased from −84 ± 60 pA to −4831 ± 3657 pA (mean ± SD, n=6), which confirms that dependence of T314A/WT heteromeric channels on intracellular Na^+^ is significantly diminished, compared to WT KCNT1 channels.

**Figure 5.**
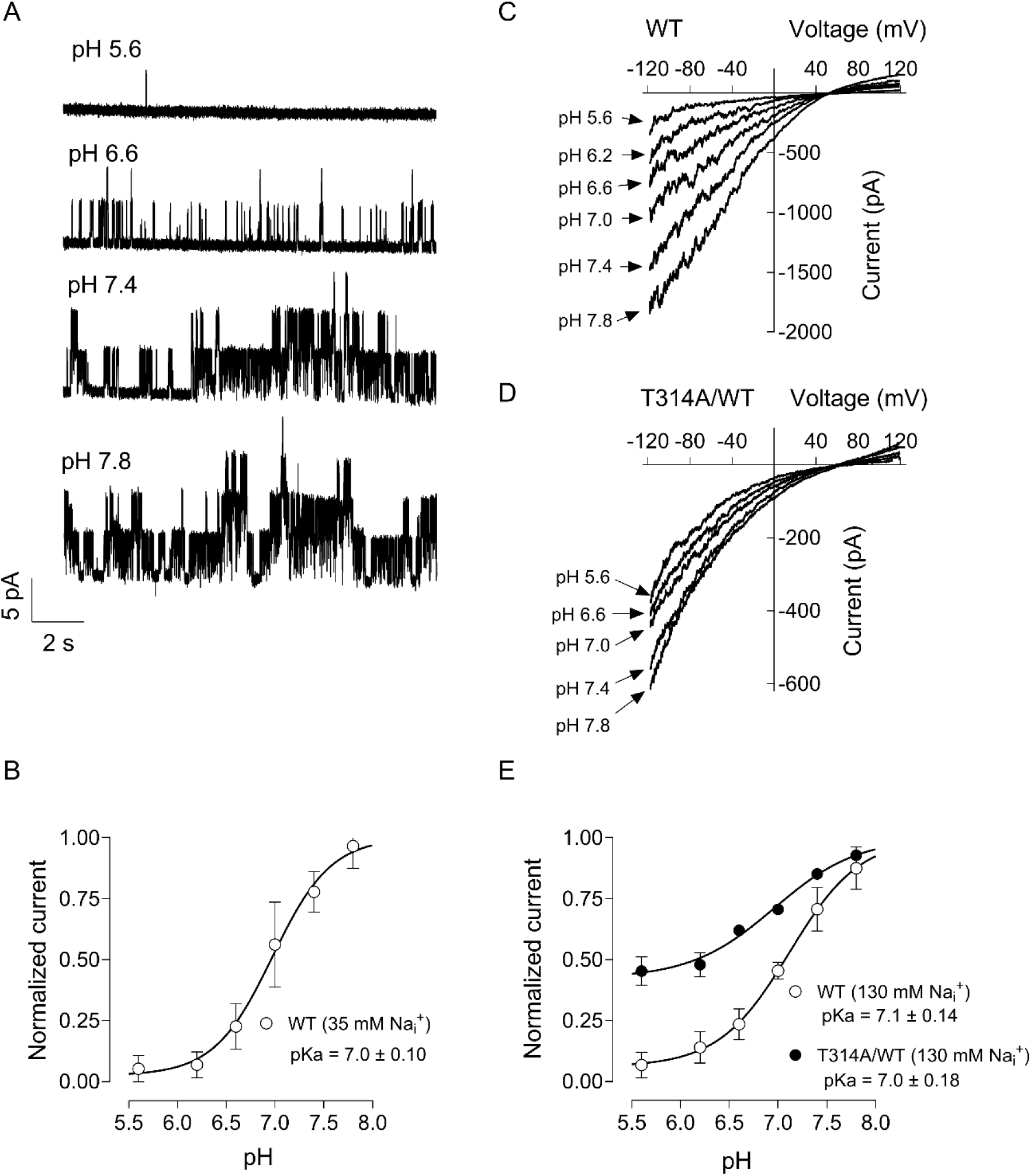
T314A *KCNT1* mutation affects pH dependence of KCNT1 current. **A**. WT KCNT1 single channel current traces recorded at 0 mV in inside-out patches using solution A in the pipette and D in the bath, affording physiological K^+^ gradient, at different intracellular pH. **B**. Dependence of the outward KCNT1 current amplitude on intracellular pH. WT KCNT1 current amplitudes at different pHs were obtained either from recordings similar to those shown on panel A, or I-V plots recorded in response to 100 ms ramps from −120 to 120 mV. The curve represents Hill equation (see Methods) fitted to the experimental data points with pKa 7.0 ± 0.10 and Hill slope 1.5 (n=4-8). **C, D.** Examples of the I-V plots recorded in response to 100 ms ramps from −120 to 120 mV in inside-out patches from cells expressing either WT KCNT1 alone (**C**) or T314A and WT KCNT1 together (**D**) at different intracellular pH. Solution B was used in the pipette and solution E containing 130 mM NaCl perfused the intracellular side of the membrane. **E**. Dependence of the inward WT and T314A/WT KCNT1 current amplitude on intracellular pH. Normalized current amplitudes at −100 mV and different pHs were obtained from recordings similar to those shown on panels C and D. The curves represent Hill equation fitted to the experimental data with pKa 7.1 ± 0.14 and Hill slope 1.2 (n=4-6) for the WT, and pKa 7.0 ± 0.18, Hill slope 1.0, and pH-independent component (equation 1, “Bottom”, see Methods) of 0.42 ± 0.04 (n=4) for T314A/WT channels.

The pH dependence of the WT inward KCNT1 current recorded in the presence of high intracellular Na^+^ remained virtually unchanged, compared to the outward current (pK_a_ 7.1 ± 0.14, and near complete block at pH 5.6 (n=6; Fig. 5C, E). KCNT1 current recorded in cells transfected with equal amounts of WT and T314A plasmids displayed much weaker dependence on pH_i_, compared to WT current, with similar pK_a_ (7.0 ± 0.18, n=4), but only about 50% block at pH 5.6 (Fig. 5D, E).

### 3.3 T314A mutation affects KCNT1 pharmacology

Recently we identified two KCNT1 blockers, antrafenine and nelfinavir, which inhibit WT and three epilepsy-causing mutant KCNT1 channels with high potency (Ricos et al. 2025). As these drugs are either currently (nelfinavir) or were previously (antrafenine) used to treat human disease (Berry et al. 1983; Ricos et al. 2025), they provide a possible avenue for development of a specific therapy for *KCNT1*-related epilepsies. Both drugs, however, are predicted to interact with the side chain of T314 in KCNT1 channel pore (Ricos et al. 2025), and mutations in this position may affect the drugs’ efficacy. Again, as T314A currents are not measurable in inside-out patches, we first compared the inhibition of the WT and T314A mutant KCNT1 currents using high concentrations of antrafenine and nelfinavir in whole-cell patch clamping. At 10 µM in the bath solution, both antrafenine and nelfinavir completely blocked WT KCNT1 current (Fig. 6A, B). The notable difference between the drugs was the time course of the inhibition (Fig. 6A, B), the reasons for which was not investigated further in this work. To compare the efficacy of antrafenine and nelfinavir in inhibiting T314A KCNT1 channels, we compared the amplitudes of the inward K^+^ currents before and after application of the drug to the bath. In contrast to WT KCNT1, T314A KCNT1 current was only reduced by 13.6 ± 9.1% (n=10) in the presence of 10 µM antrafenine in the bath (Fig. 6C). However, 10 µM of nelfinavir in the bath did inhibit T314A KCNT1 by 84.1 ± 6.9% (n=5) (Fig. 6D). For more accurate comparisons of the efficacies, we used inside-out patch clamp of cells expressing either WT KCNT1 alone or both WT and T314A KCNT1 channels. Co-expression of WT and T314A channels not only makes KCNT1 currents measurable in inside-out patches, but also better reflects heterozygous expression of pathogenic T314A mutant in people with *KCNT1*-related epilepsy. Both, antrafenine and nelfinavir, inhibited inward WT KCNT1 currents recorded in inside-out patches using the reversed K^+^ gradient with efficacies (IC_50_s of 25 ± 10 nM (n=5) and 29 ± 3 nM (n=6) for antrafenine and nelfinavir, respectively) similar to those reported previously using the physiological K^+^ concentrations (Fig. 6E, F) (Ricos et al. 2025). In contrast, the maximum inhibition of T314A/WT current by 5 µM antrafenine was just 31 ± 8% (IC_50_ could not be reliably determined), and nelfinavir blocked T314A/WT current with IC_50_ of 400 ± 116 nM (n=7; Fig. 6E, F).

**Figure 6.**
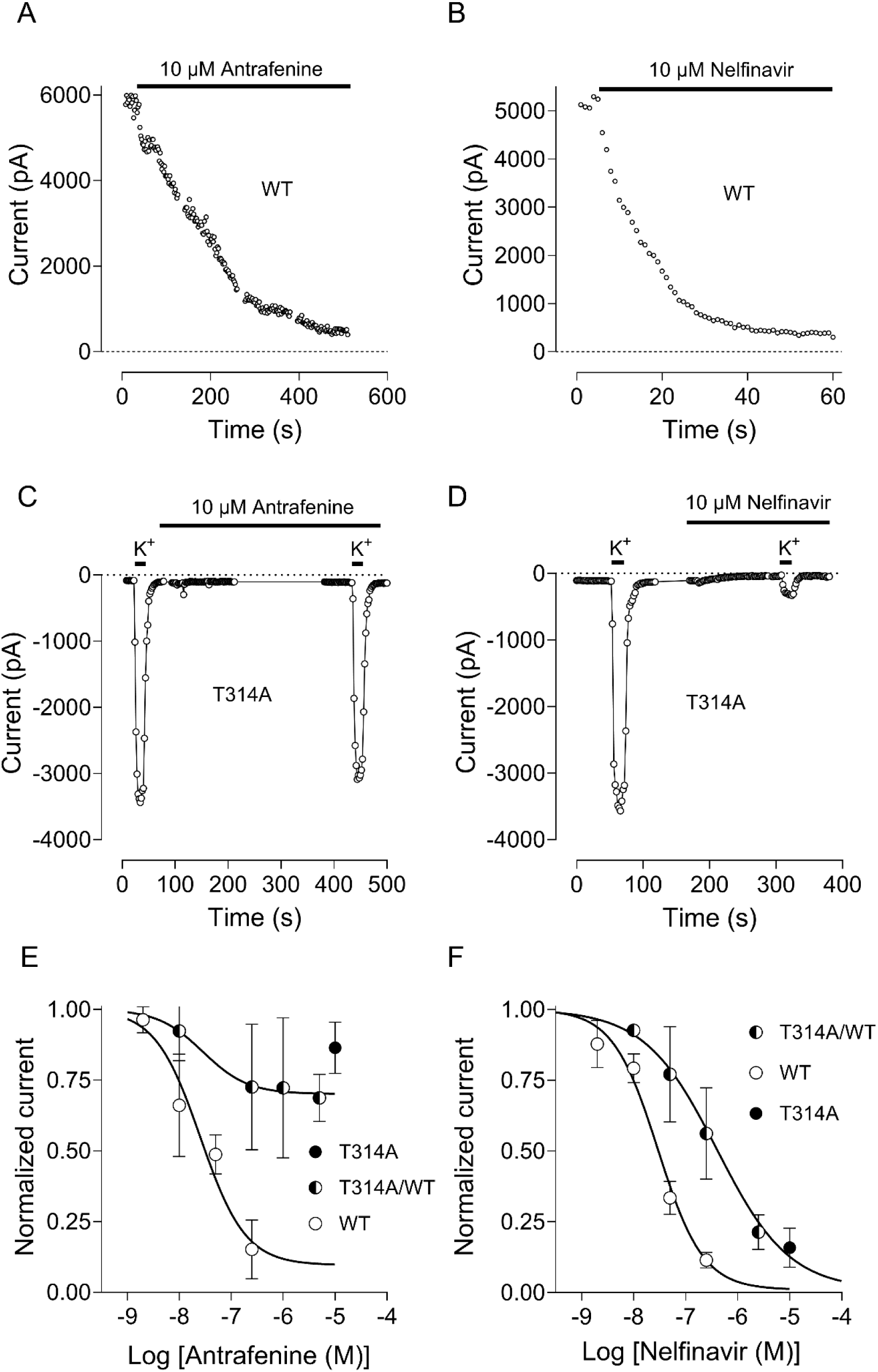
T314A *KCNT1* mutation weakens KCNT1 current inhibition by antrafenine and nelfinavir. **A, B.** Time course of WT KCNT1 current inhibition by 10 µM antrafenine (**A**) and 10 µM nelfinavir (**B**) in whole cell patch clamp. Each point represents current amplitude measured at 10 mV from the I-V plots similar to those shown in Fig 1A. **C, D.** The effects of 10 µM antrafenine (**C**) and 10 µM nelfinavir (**D**) on the inward K^+^ current in cells expressing T314A KCNT1. Each point represents current amplitude measured at −100 mV from the I-V plots similar to those shown in Fig. 1A. The solution A in the bath was briefly replaced with solution B, containing 130 mM K^+^, and the maximum inward current was used to compare the effects of the drugs. **E, F.** Dose dependent inhibition of the inward WT and T314A/WT currents obtained from I-V plots similar to those shown in Fig. 5 C, D (inside-out patch, inverse K^+^ gradient) by antrafenine (**E**) and nelfinavir (**F**). Amplitude of the current at −100 mV measured in the presence of different concentrations of the drug was normalised to the current amplitude recorded before application of the drug. Solid curves represent the fits of Hill equation with slope −1 for all curves, except for T314A/WT on panel F (slope −0.6), and the IC_50_s stated in the text. Filled symbols in panels E and F represent the average data from the experiments similar to those shown in panels C and D (10 µM Antrafenine or 10 µM Nelfinavir, correspondingly; whole-cell) for T314A mutant.

### 3.4 *In silico* modelling of antrafenine and nelfinavir binding in T314A KCNT1 pore

Antrafenine and nelfinavir were first identified as potential high affinity blockers of KCNT1 channel by virtual screening of a library of approved drugs using *in silico* docking of drug molecules to the known structure of chicken KCNT1 channel pore (Cole et al. 2020; Ricos et al. 2025). It was predicted that both drugs would interact with T314 residue in the inner part of the selectivity filter (Ricos et al. 2025). *In silico* modelling shows that changing threonine at position 314 in KCNT1 pore structure to alanine removes critical hydrogen bond interactions for both antrafenine and nelfinavir, however, additional hydrogen bond interaction of nelfinavir with F312 remains intact (Fig. 7).

**Figure 7.**
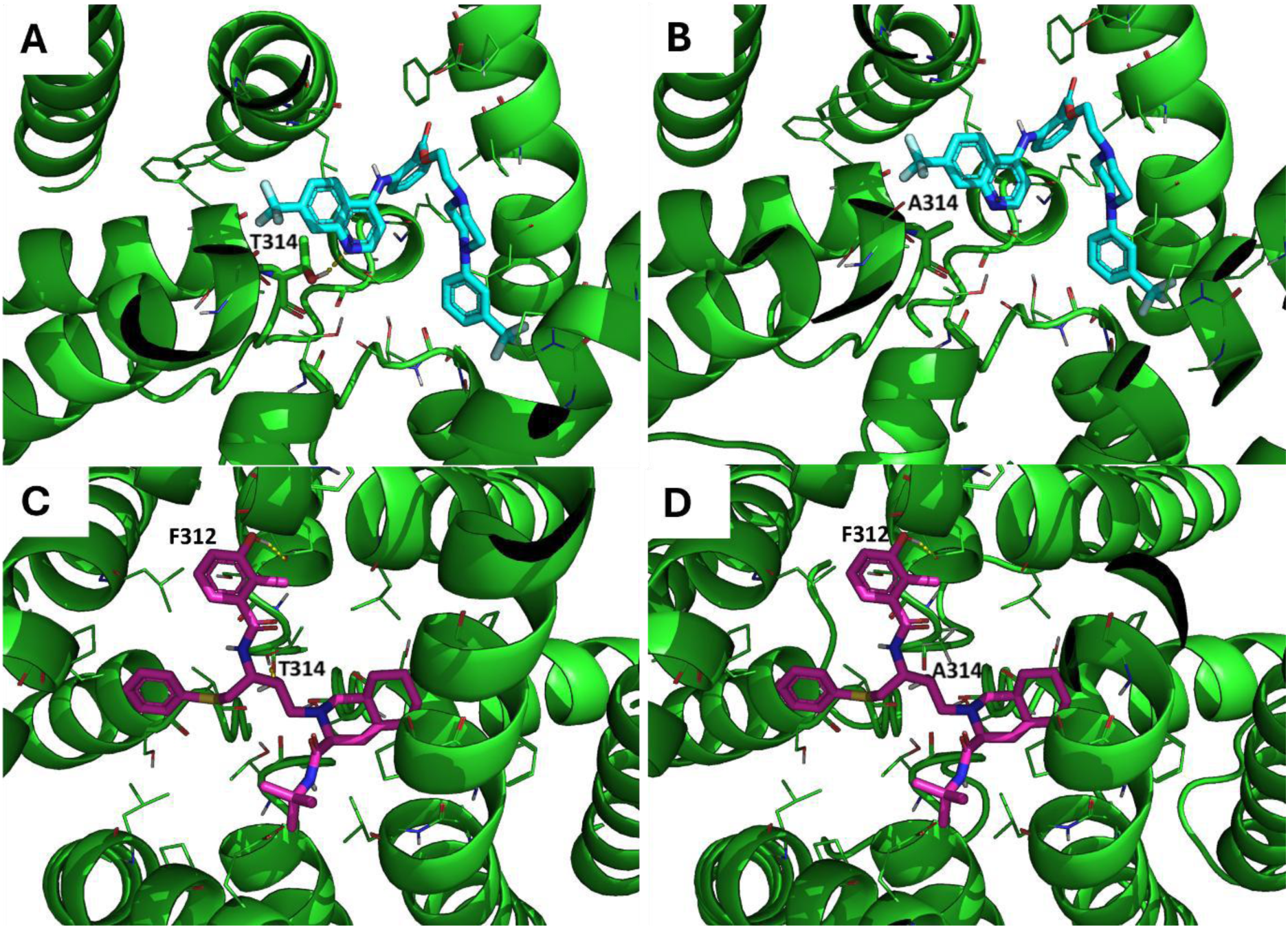
T314A *KCNT1* mutation weakens the binding affinity of antrafenine and nelfinavir. **A.** Antrafenine (cyan) is predicted to make a key hydrogen-bonding interaction with T314 (protein shown in green). **B.** The T314A mutant (protein shown in green) is predicted to lose a key hydrogen-bonding interaction with Antrafenine (cyan). **C.** Nelfinavir (magenta) is predicted to make a key hydrogen-bonding interaction with F312 and T314 (protein shown in green). **D.** The T314A mutant (protein shown in green) loses a key hydrogen-bonding interaction with Nelfinavir (magenta).

### 3.5 Seizure phenotype of T314A KCNT1 *Drosophila* model cannot be corrected with antrafenine and nelfinavir

Previously we generated *Drosophila melanogaster* lines carrying human KCNT1 with patient mutations, G288S, R398Q and R928C, to screen KCNT1 inhibitors *in vivo* (Ricos et al. 2025). Out of five drugs tested, only antrafenine and nelfinavir inhibited WT and mutant KCNT1 channels at low nanomolar concentration range and significantly suppressed seizure phenotype in all tested fly lines (Ricos et al. 2025). The T314A KCNT1 mutant channel investigated here is not inhibited by antrafenine at low micromolar range and exhibits much lower sensitivity to nelfinavir, compared to WT KCNT1 (Fig. 6). To test whether the reduced efficacy of antrafenine and nelfinavir against T314A KCNT1 *in vitro* is also seen *in vivo*, we generated *Drosophila* line carrying human T314A KCNT1, and, for comparison, lines carrying either WT KCNT1, or KCNT1 with investigated previously patient mutations R928C or G288S.

In bang-sensitive assay, flies not carrying human KCNT1 (“No injection control”) rarely showed seizures (0.85 ± 0.18%, n = 20; mean ± SEM), whereas flies expressing WT KCNT1 showed a low seizure burden (13.3 ± 1.1%, n=23; p < 0.0001), consistent with the low seizure phenotype as reported previously for WT KCNT1 (Hussain et al. 2024) (Fig. 8A). Importantly, all *Drosophila* lines with human KCNT1 patient mutations exhibited much stronger seizure phenotypes, compared to flies expressing WT KCNT1 (p < 0.0001; Fig 8A). Flies expressing T314A showed significantly higher seizure percentage (59.95 ± 2.27%, n=54), compared to flies carrying the patient KCNT1 mutations R928C (40.1 ± 2.0%; p<0.0001, n=28) or G288S (33.0 ± 1.8%; p<0.0001, n=25). As expected, both antrafenine and nelfinavir significantly reduced seizure burden in R928C and G288S flies, close to the levels seen in flies expressing WT KCNT1 but had no effect on seizures in flies carrying the T314A KCNT1 mutation (Fig. 8 B, C).

**Figure 8.**
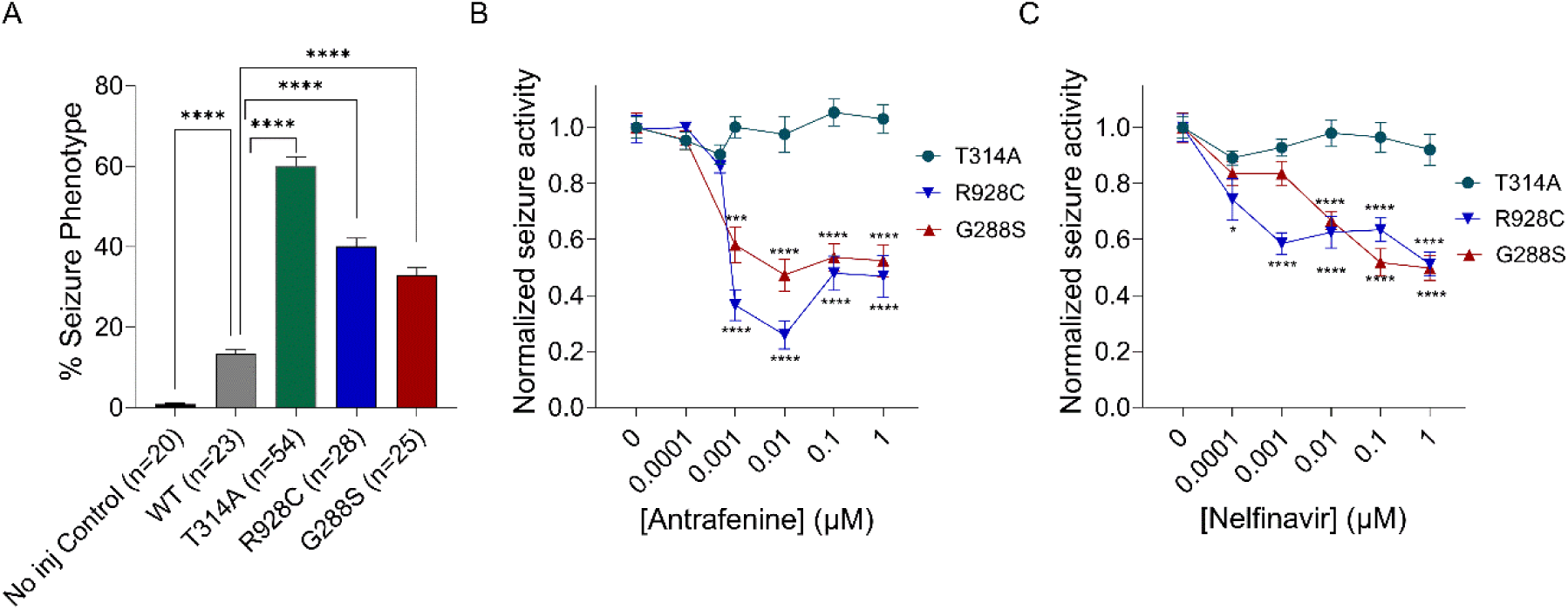
Seizure phenotype of *Drosophila KCNT1* T314A mutant line is not affected by antrafenine and nelfinavir. **A.** *Drosophila* expressing either T314A, R928C or G288S mutant human KCNT1 in GABAergic neurons show a significantly stronger seizure phenotype in the bang sensitive behavioural seizure assay than *Drosophila* expressing WT KCNT1 or not injected flies. Y-axis represents percentage of flies showing a seizure phenotype. (**** p<0.0001, compared to WT). “n” is number of groups analysed independently with 10-20 flies in each, 200 minimum total number of flies for each condition. **B**. Antrafenine significantly reduces seizure phenotype in R928C and G288S *Drosophila* lines, but not in T314A. Y-axis here and panel C represents seizure activity at each drug concentration normalised to seizure activity in the absence of the drug shown in panel A. (****p<0.0001, ***p=0.0001, compared to zero drug concentration). **C**. Nelfinavir significantly reduces seizure phenotype in R928C and G288S *Drosophila* lines, but not in T314A. (****p<0.0001, **p=0.0011, compared to zero drug concentration).

## 4. DISCUSSION

In this study we characterized the biophysical and pharmacological properties of the KCNT1 channel carrying the epilepsy-causing human mutation T314A, both for homomeric mutant channels and for heteromeric T314A/WT channels that reproduce the heterozygous state of affected patients. The mutation was previously reported in a patient with developmental epileptic encephalopathy (Bonardi et al. 2021). It was found that T314A mutation simultaneously removes the sensitivity of KCNT1 to its three principal physiological regulators, intracellular Na^+^, membrane voltage and intracellular pH. It reduces KCNT1 unitary conductance more than ten-fold, and reshapes the pharmacology of the channel, abolishing block by antrafenine and markedly weakening block by nelfinavir. In every assay, heteromeric T314A/WT channels displayed properties intermediate between those of WT and homomeric T314A channels. As such diverse properties all converge on a single residue in the pore, the results identify T314 as part of a gate that integrates the polymodal regulation of KCNT1, rather than as a determinant of any one of these processes in isolation.

T314 lies at the cytoplasmic end of the KCNT1 selectivity filter signature sequence ^314^TVGYGD^319^, at the position equivalent to the innermost K^+^-coordinating site of the filter (Zhang et al. 2023). In the outwardly-rectifying two-pore-domain (K2P) potassium channels, the homologous threonine is a critical element of a “selectivity-filter gate” (also termed the C-type gate), which acts as the principal gate controlling channel opening (Bagriantsev et al. 2011; Schewe et al. 2016). A defining feature of this filter gate is that chemically and physically distinct stimuli, voltage, intracellular and extracellular pH, temperature, mechanical force and lipids, do not operate through independent structures but converge on a single gate to control opening (Bagriantsev et al. 2011). Furthermore, the voltage dependence of K2P channels is not produced by a canonical voltage sensing domain but arises from the movement of permeant ions within the filter itself, so that mutation of the threonine within the selectivity filter abolishes voltage dependent gating (Schewe et al. 2016; Aldakul et al. 2025). Recent large scale atomistic simulations have shown that this threonine forms the innermost (S4) K^+^ coordinating site, and that its substitution removes K^+^ coordinating oxygen atoms, lowering K^+^ occupancy at S4, reducing single channel conductance and abolishing the ion flux dependent voltage gating of the filter (Aldakul et al. 2025).

The concurrent loss of voltage, Na^+^ and pH sensitivity together with a large fall in conductance observed in T314A KCNT1 is precisely what would be predicted if T314 performs an analogous filter-gating role in KCNT1. We therefore suggest that T314 forms part of a selectivity filter gate that integrates the regulation of KCNT1 by intracellular Na^+^ and pH and, through ion occupancy of the filter, underlies its intrinsic voltage dependence. This notion is supported by several lines of experimental evidence. The near-linear, voltage independent current–voltage relationship of T314A, documented here and previously (Rychkov et al. 2022), mirrors the loss of voltage gating produced by the equivalent selectivity filter threonine mutation in K2P channels and is consistent with disruption of ion flux dependent gating at the filter (Schewe et al. 2016; Aldakul et al. 2025).

The loss of Na^+^ dependent activation and of inhibition by intracellular protons, as well as activation by loxapine, due to a mutation of a single residue not directly involved in either Na^+^ binding or protonation is explained if all these stimuli ultimately act by setting the conformation of the same filter gate, so that modifying that gate renders the channel unresponsive to any stimulus. The greater than ten-fold reduction in unitary conductance follows logically from mutating a residue that forms the innermost K^+^-binding site of the filter. A gating role for this position was recently inferred from a different substitution, T314C, which rendered KCNT1 voltage-independent while retaining Na^+^ sensitivity (Cole, Pilati, and Lippiat 2021). Our data extend that idea to the clinically occurring T314A mutation and show that the more disruptive alanine substitution decouples the channel not only from voltage but simultaneously from Na^+^, pH and much of its conductance, while also reshaping its drug sensitivity.

How a single filter residue can control such diverse inputs is illustrated by the closely related Slo-family channel MthK, in which the conserved selectivity filter threonine (T59, equivalent to T314) is the residue that both sets ion permeation and transmits the allosteric signal between the cytoplasmic activation gate and the selectivity filter, through a collective motion of the inner helices that places a conserved isoleucine against the threonine side chain (Kopec, Rothberg, and de Groot 2019). In this framework the filter threonine is the node at which the cytoplasmic gating apparatus and the selectivity filter gate communicate. This is directly relevant to KCNT1, as in both Slo-family and K2P channels gating at the selectivity filter is allosterically coupled to the cytoplasmic gating apparatus, and the cryo-electron microscopy structures of Slo2.2 show that Na^+^ binding within the RCK gating ring drives a concerted opening transition (Hite and MacKinnon 2017; Hite et al. 2015; Zhang et al. 2023). Therefore, T314 is not the sole gate of KCNT1 but a filter element functionally coupled to the Na^+^-sensing cytoplasmic ring, with the T314A mutation uncoupling the filter from that machinery.

The intermediate behavior of T314A/WT channels across voltage dependence, Na^+^ and K^+^ sensitivity, pH dependence, single-channel conductance and drug block, is consistent with random co-assembly of WT and mutant subunits into heterotetramers of mixed stoichiometry, each contributing partially to the composite phenotype. This is physiologically important, because patients carrying T314A are heterozygous and their neurons therefore co-express WT and mutant subunits. The heteromeric channels are thus likely to be the most disease-relevant species, and their partial retention of Na^+^, pH and drug sensitivity has direct consequences for how the mutation might be targeted pharmacologically.

Antrafenine and nelfinavir were previously identified as high-potency KCNT1 blockers that bind within the intracellular pore vestibule and are predicted to be coordinated by the side chain of T314 (Cole et al. 2020; Ricos et al. 2025). Removing that side chain by the T314A substitution would therefore be expected to compromise drug binding, and this is what we observed: antrafenine, whose predicted contacts depend heavily on T314, lost essentially all blocking activity against the mutant channel, whereas nelfinavir, which makes additional contacts with F312 within the vestibule, retained the ability to block but with substantially lower potency. The *in-silico* models of antrafenine and nelfinavir binding to the T314A KCNT1 pore reproduced this differential loss of affinity, providing an independent structural rationale for the observed pharmacology and reinforcing the conclusion that T314 is a key determinant of the binding of both drugs.

The *in vivo* consequences of this altered pharmacology were tested in a *Drosophila* model expressing human T314A KCNT1. In contrast to flies expressing other epilepsy-causing KCNT1 mutations, whose seizure-like phenotypes are ameliorated by antrafenine and nelfinavir (Ricos et al. 2025), the seizure phenotype of the T314A model was not corrected by either drug (Fig. 8). This outcome closely tracks the *in vitro* pharmacology: antrafenine does not inhibit T314A channels, and the greatly reduced potency of nelfinavir means that the concentrations needed to suppress mutant channel activity are unlikely to be reached at tolerated doses. Since the same compounds are effective in *Drosophila* expressing other KCNT1 mutants, the failure here is clearly attributed to loss of target engagement at the mutant channel rather than to differences in drug uptake, distribution or metabolism.

These findings carry a clear message for the pharmacological treatment of KCNT1-related epilepsy. Most pathogenic KCNT1 variants are gain-of-function and act by increasing channel activity, and inhibition of the overactive channel is the rationale behind current and proposed therapies (Lim et al. 2016; Ricos et al. 2025). Results presented here show that a mutation located within the drug-binding region of the pore can abolish or severely blunt the action of otherwise potent pore-blocking drugs, so that a compound effective against the WT channel and several other disease variants is essentially inactive, both in vitro and *in vivo*, against T314A. Pore-residue mutations such as T314A may therefore be intrinsically difficult to treat with pore-directed blockers, and effective therapy for these patients may require drugs that engage sites distinct from the mutated residue, or strategies that do not depend on direct pore block. More broadly, the data underscore the importance of testing candidate drugs against each specific mutation before clinical benefit is assumed, and they establish T314 as both a central element of KCNT1 gating and a critical determinant of the channel’s pharmacology.

## Acknowledgements

This study was funded by an NHMRC Senior Research Fellowship 1104718 (L.M.D.), NHMRC Ideas Grant 2028987 (L.M.D., G.R., R.H.), Channel 7 Childrens’ Research Foundation (now Firefly) Grants 12720287 & 19713932. S.M.B was funded by a NHMRC Investigator Grant (APP2008727). We thank the Adelaide University for funding assistance and Phenomics Australia and the Australian *Drosophila* Transgenics Facility at the Peter MacCallum Cancer Centre for providing financial subsidy for *Drosophila* injections.

## Author Contributions (CRediT)

**Sharmeen Saqib**: Writing – original draft, Writing – review & editing, Visualization, Investigation, Data curation, Formal analysis. **Rashid Hussain**: Writing – original draft, Writing – review & editing, Investigation, Methodology, Investigation, Funding acquisition, Formal analysis. **Zeeshan Shaukat**: Writing – original draft, Writing – review & editing, Methodology, Formal analysis. **Katie J. Simmons**: Writing – original draft, Writing – review & editing, Visualization, Methodology, Investigation, Data curation, Conceptualization, Formal analysis. **Jonathan D. Lippiat**: Writing – original draft, Writing – review & editing, Methodology, Validation, Conceptualization. **Stuart M. Brierley**: Writing – review & editing, Resources, Validation, Conceptualization. **Michael G. Ricos**: Writing – review & editing, Visualization, Methodology, Validation, Conceptualization. **Leanne M. Dibbens**: Writing – original draft, Writing – review & editing, Supervision, Resources, Project administration, Funding acquisition, Conceptualization. **Grigori Y. Rychkov**: Writing – original draft, Writing – review & editing, Visualization, Methodology, Investigation, Funding acquisition, Validation, Data curation, Conceptualization, Formal analysis.

## Data Availability Statement

All data supporting the findings of this study are available within the article. Additional data are available from the corresponding author upon reasonable request.

